# CUSSCO: A clearing method optimised for large and complex organoids

**DOI:** 10.64898/2026.11.30.770157

**Authors:** Luca Verger, Vincent Gauthier, Declan Moran, Daniel Petrossian, Chloe Admane, Nicole Dvorak, Alice Edmonds, Kady Jones, Alexandra Damerau, Raphael Blain, Irene Zebochin, April Rose Foster, Mark C. Coles, Christopher D. Buckley, Stephanie G. Dakin, Adrien Hallou, Claudia Monaco, Franziska Denk, Muzlifah Haniffa, Ghada Alsaleh, Fränze Progatzky

## Abstract

Organoids are powerful three-dimensional (3D) models of human tissue development, homeostasis, and disease. Advances in organoid engineering, including increased cellular diversity, spatial organisation, and long-term maturation, have yielded larger, more complex structures, routinely reaching several hundred micrometres to multiple millimetres in diameter. While such organoids enable the study of intricate cell-cell interactions and responses to environmental exposures, existing optical clearing techniques are largely optimised for samples under ∼300 µm, and dedicated protocols allowing deep, high-resolution whole-mount imaging in these larger models remain lacking. Here, we describe a Combined User-Friendly Strategy for the Staining and Clearing of large Organoids (CUSSCO). This clearing protocol leverages a novel refractive-index matching reagent, OrganoRIM, to enable efficient optical clearing of organoids up to ∼3 mm in diameter. This low-toxicity approach is compatible with diverse organoid types, preserves endogenous reporter fluorescence, supports immuno-labelling and requires only 4 days from sample fixation to imaging. We further extend the workflow to whole murine organs and human biopsies through E-CUSSCO. Together, CUSSCO and E-CUSSCO provide flexible and scalable optical clearing workflows for large organoids, murine and human tissues, enabling high-resolution 3D imaging across increasingly complex biological systems, supporting investigations of tissue organisation, cellular interactions and responses to environmental perturbations.

## Introduction

3D imaging provides insights into complex biological structures, such as vascular and neuro-glial networks, that are otherwise impossible to fully appreciate using conventional two-dimensional approaches. Advances in confocal, two-photon and light-sheet microscopy, together with optical clearing protocols, have transformed our ability to visualise intact tissues at cellular and subcellular resolution [1-8]. By reducing light scattering through refractive index (RI) matching, tissue clearing enables high-resolution imaging deep within intact biological samples [1, 6-8].

Over the past decade, numerous tissue-clearing protocols have been developed, primarily for whole-organ imaging in neuroscience [1, 9]. Solvent-based methods, including 3DISCO and iDISCO+, achieve high tissue transparency but rely on toxic organic solvents that can induce tissue shrinkage and compromise endogenous fluorescence [10-12]. Aqueous-based approaches, including CUBIC, CLARITY and passive CLARITY (PACT), improve fluorescence preservation but often require longer processing times, specialised equipment or additional optimisation for antibody-based immunolabelling [13-16]. Other strategies, such as SHIELD, use chemical crosslinking to preserve tissue architecture but introduce additional processing steps and specialised reagents [17]. Although these approaches have enabled imaging of increasingly large specimens, few are specifically optimised for fragile samples in the ∼300 µm to 3 mm size range [13, 15, 18, 19].

This methodological gap is particularly relevant for organoids, which are increasingly used to model tissue development, disease and responses to environmental exposures. Advances in organoid engineering have enabled the incorporation of multiple cell types, including immune, neural and vascular components, resulting in larger and more structurally complex 3D models [20-23]. These models offer opportunities to investigate how environmental perturbations affect tissue organisation and interactions between different cellular compartments [24, 25]. However, their increasing size and complexity create a need for imaging approaches that preserve three-dimensional architecture while resolving cellular responses throughout the specimen.

Existing organoid-specific clearing protocols, such as Fructose-Glycerol [26] and adapted ScaleS [27, 28], typically focus on smaller samples (100–300 µm). Whole-organ clearing approaches, in contrast, can require prolonged processing or harsh chemical treatments that may compromise fragile organoid structures, including their extracellular matrix scaffolds [27, 29, 30]. Other approaches, including expansion microscopy, enable high-resolution imaging but alter sample dimensions and increase imaging volumes [31, 32]. Commercial clearing reagents, including Visikol HISTO-M and EasyIndex 1.52, offer additional alternatives, although proprietary formulations can limit protocol adaptation and optimisation. Together, these limitations highlight the need for an accessible, adaptable clearing workflow specifically designed for large organoids.

Here, we present CUSSCO, a Combined User-friendly Strategy for the Staining and Clearing of Organoids (Fig. 1A, D). CUSSCO combines aqueous-based clearing with efficient immunolabelling and incorporates OrganoRIM, a urea-free refractive index matching reagent optimised for fragile samples. We demonstrate its applicability across diverse organoid systems, including skin, synovial and vascular organoids, while preserving endogenous fluorescence and enabling deep three-dimensional imaging (Fig. 1E–H). We further extend this approach to thick tissue slices and whole organs through E-CUSSCO, enabling sequential light-sheet and confocal imaging following additional sectioning and immunolabelling. Together, these methods provide an accessible framework for high-resolution 3D imaging of increasingly complex biological models, including those used to investigate environmental exposures and their effects on tissue organisation and cellular interactions.

**Figure 1.**
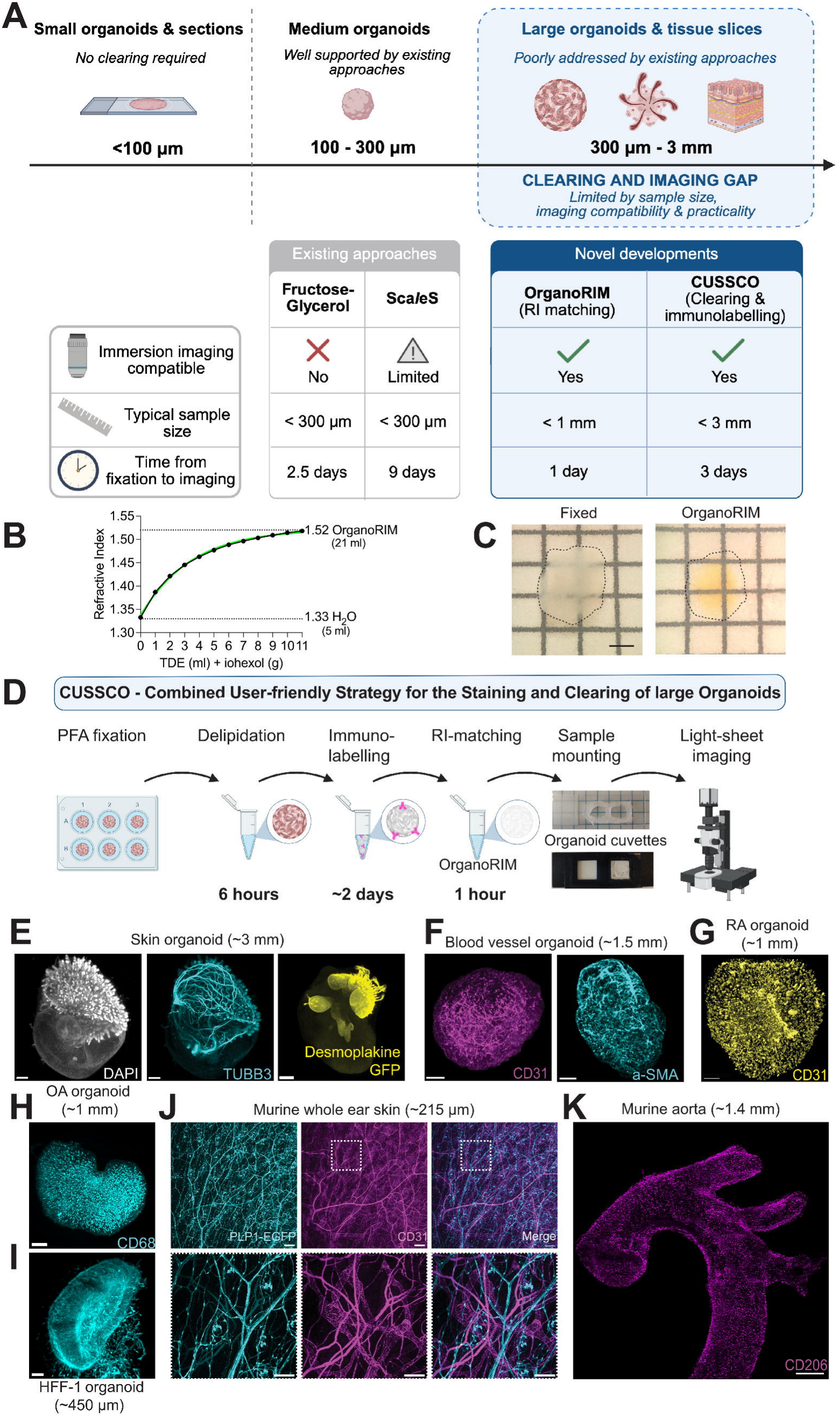
Development of OrganoRIM and CUSSCO for clearing and immunolabelling of large organoids and small murine organs. **(A)** Overview of existing organoid clearing approaches, including duration, compatible sample size ranges and imaging modalities. **(B)** Refractive index (RI) of OrganoRIM as a function of increasing concentrations of iohexol and 2,2′-thiodiethanol (TDE) in water. RI increase followed a one-phase association model (green fit; R^2^ = 0.9982, sum of squares = 0.00019), reaching a final RI of 1.5179 ± 0.0010 (95% confidence interval, n = 3). **(C)** Representative stereomicroscope images of HDF-HUVEC organoid before and after OrganoRIM immersion for 1 hour. Scale bar = 1 mm. **(D)** Schematic overview of the CUSSCO workflow for large organoids, including fixation, clearing, immunolabelling, full-thickness 3D imaging and downstream image analysis, with approximate duration of each step indicated. **(E-K)** Light-sheet and confocal fluorescence microscopy images of (E) iPSC-derived human skin organoid after CUSSCO clearing and immunolabelling, showing nuclei (DAPI), neurons (TUBB3) and Desmoplakin (DSP)|GFP after CUSSCO clearing, demonstrating preservation of endogenous fluorescence. (F) iPSC-derived human blood vessel organoids after CUSSCO clearing and immunolabelling for endothelial (CD31, BioLegend) and mural cell (α-SMA) markers. (G) Primary human RA organoids after CUSSCO clearing and immunolabelling for endothelial cells (CD31, R&D Systems). (H) Primary human OA organoid after CUSSCO clearing and immunolabelling for macrophages (CD68, AB224029). (I) HFF-1 organoid after CUSSCO clearing and immunolabelling for activated fibroblasts (DKK3). (J) Full-thickness murine ear skin following CUSSCO clearing and immunolabelling, showing preservation of the endogenous PLP1-EGFP glial reporter signal together with CD31 immunolabelling of endothelial cells (R&D Systems). (K) Wholemount mouse aorta following CUSSCO clearing and immunolabelling for macrophages (CD206). Scale bars: 500 µm (E), 300 µm (F), 150 µm (G), 300 µm (H), 100 µm (I), 200 µm (top) and 100 µm (bottom) (J), 500 µm (K). Representative of (E) n=20, (F) n=3, (G) n=15 organoids, (H) n=4 organoids, (I) n=4 organoids, (J) n=3 mouse ears, (K) n=5 mouse aortas. Approximate Z-axis sample thickness in parenthesis.

## Materials and Methods

### Reagents and solutions

#### Delipidation reagent (CUBIC-L)

CUBIC-L was prepared by mixing 10% (wt/wt) *N*-butyldiethanolamine (Tokyo Chemical Industries, B0725) and 10% (wt/wt) Triton X-100 (Sigma-Aldrich, T8787) in deionized water. For preparation of 100 g of CUBIC-L, 10 g of *N*-butyldiethanolamine and 10 g of Triton X-100 were dissolved in 80 g of deionized water using a magnetic stirrer. The reagent was stored at room temperature (RT) and was stable for up to 6 months. Alternatively, CUBIC-L can be purchased (CUBICStars, CSCR001) [16].

#### Permeabilisation solution

The permeabilisation solution consisted of 0.2% (wt/wt) Triton X-100, 20% (wt/wt) dimethyl sulfoxide (DMSO; Sigma-Aldrich, 472301), and 0.3 M glycine (Sigma-Aldrich, 50058) in PBS (VWR, 437117K).

#### Blocking solution

The blocking solution contained 0.2% (wt/wt) Triton X-100, 10% (wt/wt) DMSO, and 6% (vol/vol) donkey serum (Bio-Rad, C06SBZ) in PBS.

#### PBS–Tween with heparin (PTwH)

PTwH was prepared by supplementing PBS with 0.2% (wt/wt) Tween-20 (Sigma-Aldrich, P2287) and 10 µg/mL heparin sodium salt (Sigma-Aldrich, H3393).

#### Refractive index matching reagent (OrganoRIM)

OrganoRIM was prepared by dissolving iohexol (initially 1 g; Serumwek Bernburg 18003) and 2,2′-thiodiethanol (TDE; initially 1 mL; Sigma-Aldrich, 166782) in 5 mL of deionized water using a heated magnetic stirrer set to 50 °C. Following complete dissolution, the refractive index (RI) of the solution was measured using a handheld refractometer. Additional iohexol and TDE were incrementally added, with RI measured after each addition, until a final RI of approximately 1.52 was reached. The final formulation contained a total of 11 g iohexol and 11 mL TDE.

#### Primary antibody incubation buffer

Primary antibodies were diluted in PTwH supplemented with 5% (wt/wt) DMSO and 3% (vol/vol) donkey serum, as described in the iDISCO+ protocol [11, 33].

#### Secondary antibody incubation buffer

Secondary antibodies were diluted in PTwH supplemented with 3% (vol/vol) donkey serum, as described in the iDISCO+ protocol [11, 33].

*Primary antibodies:* goat anti-CD31 (1:300; R&D Systems, AF3628), mouse anti-CD31 (1:100; BioLegend, 303102), mouse IgG1 anti-CD31 (1:70; DAKO, M0823), mouse anti-α-SMA (1:500; Abcam, AB7817), rabbit anti-PGP9.5 (1:300; Proteintech, 14730-1-AP), mouse IgI2b anti-DKK3 (1:200; Proteintech, 66758-1-Ig), rabbit anti-TUBB3 (1:100; Abcam, AB18207), rabbit anti-CD68 directly conjugated to AF-647 (1:100, Abcam, AB224029; 1:50, Abcam, AB213363), mouse anti-Pan-CK directly conjugated to AF-555 (1:100; Abcam, AB279324), rabbit anti-PDGFRα (1:1000; Cell Signaling Technology, 3174S), chicken anti-GFP (1:500; Abcam, AB13970), goat anti-CD206 (1:100; R&D Systems, AF2535), anti-DKK3(1:; .

*Secondary antibodies* (all secondary antibodies apart from A21144 were raised in donkey): goat anti-mouse IgG2b Alexa Fluor 568 (1:1000; Invitrogen, A21144), anti-goat Alexa Fluor 568 (1:1000; Invitrogen, A11057), anti-goat Alexa Fluor 568 (1:500; Abcam, AB175704), anti-rabbit Alexa Fluor 647+ (1:1000; Invitrogen, A32795), anti-mouse Alexa Fluor 568 (1:1000; Invitrogen, A10037), anti-goat Alexa Fluor 594 (1:200; Abcam, AB150132), anti-goat Alexa Fluor 647+ (1:1000; Invitrogen, A32849), and anti-chicken Alexa Fluor 488 (1:500; Jackson ImmunoResearch Laboratories, 703-545-155). Nuclei were counterstained with DAPI (5 µg/ml; Sigma-Aldrich, D9542).

### Protocols

#### Fixation

HFF-1 organoids were fixed at 4 °C in 4% PFA (Chem Lab, cat. CL02.0626.5000) in PBS overnight and washed in PBS for 1 hr. All other organoids were fixed at RT in 4% PFA in PBS for 1 hr and washed in PBS for 1 hr. Mouse colons and ears were fixed at 4 °C in 4% PFA in PBS for 4 hrs and washed in PBS for 1 hr. Mouse aortas were fixed at RT in 4% PFA in PBS overnight. Human skin samples were fixed at RT in 4% PFA in PBS 24 hours.

#### Standard immuno-labelling

Unless stated otherwise, samples were stained using the following protocol: they were blocked for 1 hr at RT in 0.5% Triton-X with 10% donkey serum, incubated with primary antibodies O/N at 4 °C, washed 3 times 30 minutes in 0.5% Triton-X at RT, incubated for 4 hrs with secondary antibodies raised in donkey in blocking buffer and washed 3 times 30 minutes in 0.5% Triton-X at RT again. All steps were performed under mild agitation.

#### RI-matching with OrganoRIM

Samples were incubated in OrganoRIM at RT for at least 1 hour before imaging.

#### CUSSCO clearing and immunolabelling

Fixed samples were incubated in CUBIC-L at 37 °C in a water bath for 6 hrs, followed by washes in PBS at RT with shaking (2 × 15 min and 1 × 30 min). Samples were then incubated overnight in permeabilisation solution at 37 °C with mild agitation. The following day, samples were incubated in blocking solution for 6 hrs at 37 °C with mild agitation and subsequently transferred to primary antibody solution for overnight incubation at RT with mild agitation. Samples were washed three times in PTwH at RT with shaking (2 hrs per wash) and then incubated overnight in secondary antibody solution at RT with mild agitation. From this step onward, samples were protected from light.

After secondary antibody incubation, samples were washed three times in PTwH at RT with shaking (2 hrs per wash) and transferred to OrganoRIM for a minimum of 1 hr at RT prior to imaging. Samples could be stored in OrganoRIM at RT, protected from light, for up to several months.

#### E-CUSSCO clearing and immunolabelling

Fixed samples were incubated in CUBIC-L at 37 °C in a water bath for 2.5 days, with daily replacement of the delipidation reagent. Samples were then washed in PBS at RT with shaking (3 × 2 hrs) and incubated in permeabilisation solution at 37 °C with mild agitation for 24 hrs. Following permeabilisation, samples were incubated in blocking solution for 24 hrs at 37 °C with mild agitation and subsequently transferred to primary antibody solution for 2.5 days at RT with mild agitation. Samples were washed three times in PTwH at RT with shaking (2 hrs per wash) and then incubated in secondary antibody solution for 2.5 days at RT with mild agitation. From this step onward, samples were protected from light. After secondary antibody incubation, samples were washed three times in PTwH at RT with shaking (2 hrs per wash) and transferred to OrganoRIM for a minimum of 1 hr at RT prior to imaging. Samples could be stored in OrganoRIM at RT, protected from light, for up to several months.

#### Fructose-Glycerol

Organoids were fixed, immuno-labelled and cleared as previously described [26]. Briefly, samples were blocked and permeabilized in cold PBS containing 0.1% Triton X-100 and 0.2% BSA (organoid washing buffer, OWB) for 15 minutes after fixation. Organoids were then incubated with primary antibodies in OWB overnight at 4 °C with gentle agitation. They were washed with OWB for 2 hrs at RT shaking 3 times. Samples were incubated with secondary antibodies in OWB overnight at 4 °C with gentle agitation and washed with OWB for 2 hrs at RT shaking 3 times. They were then RI-matched in a fructose–glycerol solution (60% glycerol, 2.5 M fructose in deionized water) before imaging.

#### ScaleS

Organoids were fixed, immuno-labelled and cleared using an adapted ScaleS protocol [27, 28]. All steps were carried out under gentle agitation. After fixation, samples were immersed overnight in S0 solution (20% D-sorbitol, 5% Glycerol, 3% DMSO in PBS). Samples were then incubated in A2 solution (10% Glycerol, 4 M urea, 0.1% Triton X-100 in deionized water) for 24 h at 37°C, followed by a 24 hrs incubation in B4(0) solution (8 M urea in deionized water) at 37°C and a final incubation in A2 solution overnight at 37°C. Then, samples were washed for 6 hrs in PBS at RT and blocked in ScaleS blocking solution (2.5% BSA, 0.05% Tween 20, 0.1% Triton X-100 in PBS) for 24 hrs at 37°C. Then, samples were incubated with primary antibodies for 24 hrs at 37°C, washed two times for 2 hrs each in fresh AbScale (0.33 M urea, 0.1% Triton X-100 in PBS) at RT and incubated overnight at 37°C with secondary antibodies. Next, samples were washed in fresh AbScale for 6 hrs at RT, followed by re-blocking twice for 2 hrs each in ScaleS blocking solution. After refixation in 4% PFA for 1 hour at RT, organoids were washed in PBS ON at 4°C. For RI matching, samples were incubated in ScaleS4 solution (40% D-sorbitol, 10% Glycerol, 4 M urea, 15% DMSO in deionized water) ON at RT.

#### Tissue sectioning

After clearing and imaging, intestinal segments were washed with PBS to remove the RIM reagent and sectioned using a vibratome (500 µm thickness). Sections were then stained and cleared using the CUSSCO protocol.

### Organoids

Human dermal fibroblast (HDF) organoids were generated as previously described [34], replacing synovial fibroblasts with human dermal fibroblasts (HDFs). Human skin organoids were generated from human induced pluripotent stem cells (iPSCs) as previously described [21, 35]. Human blood vessel organoids were generated from human iPSCs as previously described [36].

HFF-1 organoids (ATCC HFF-1 SCRC-1041) were generated in poly-HEMA coated plates by placing a droplet of Matrigel + cell suspension to the wells. After 1 hour, DMEM-media containing 10% FBS, 1% Penicillin/Streptomycin was added and organoids left to self-assemble (Dvorak et al. manuscript in preparation).

Rheumatoid arthritis (RA) synovial organoids were generated by combining primary RA synovial fibroblasts, human umbilical vein endothelial cells (HUVECs) and PBMC-derived CD14+ monocytes at a 2:2:1 ratio (5 × 10^5^ cells per organoid). Cells were embedded in 20 µl Matrigel, seeded into ultra-low attachment plates and cultured in EGM-2 medium without hydrocortisone for two weeks, with medium replacement every 3–4 days.

Osteoarthritis (OA) synovial organoids were generated by combining primary OA synovial fibroblasts (2 × 10^5^), HUVECs (2 × 10^5^) and monocyte-derived macrophages (1 × 10^5^) in 25 µl Matrigel. Macrophages were differentiated from CD14+ monocytes using M-CSF (50 ng/ml) for seven days, followed by IL-4 (20 ng/ml) stimulation for 24 h. Organoids were seeded into poly-HEMA-coated plates and maintained in EGM-2 medium without hydrocortisone, supplemented with 2% FBS, with medium replacement twice weekly.

### Mice

All mouse procedures were conducted in accordance with the UK Home Office Animals (Scientific Procedures) Act 1986 (ASPA). All experiments were approved by the local Animal Welfare and Ethical Review Body (AWERB). Mice were bred and maintained under specific pathogen-free conditions in individually ventilated cages, housed on a 12 h light–dark cycle at an ambient temperature of 19–21 °C and relative humidity of 45–55%. Standard chow and water were provided ad libitum. Tissues were collected from male and female mice aged 2–4 months for analysis. The following strains were used: C57Bl6/J WT, Cx3cr1eGFP/WT CD45.1/CD45.2, made by crossing Cx3xr1eGFP/eGFP CD45.1 (B6.Cg-*Ptprc*^*a*^ *Cx3cr1*^*tm1Litt*^/LittJ, MGI: 2670351 [37]) with WT (C57BL/6J, JAX:000664); Sox10-creERT2;Rosa26tdTomato (B6.Cg-Gt(ROSA)26Sortm14(CAG-tdTomato)Hze, MGI:3809524 [38]); PLP1-EGFP (B6;CBA-Tg(Plp1-EGFP)10Wmac/J, MGI:5927608 [39]).

#### Dissections

Mice were culled by rising concentration of CO_2_ and death confirmed by cessation of circulation. To isolate the aorta, the heart was perfused with cold PBS to remove blood contamination. The aortas were then dissected and perivascular fat removed as previously described [40], and tissues collected in RPMI-1640 containing 5% FBS. Intestine were dissected in ice-cold PBS. To harvest ear skin tissue, the entire ear was collected and fixed before the cartilage was being removed by manual separation as previously described [41].

### Human tissue

Human skin samples were obtained from the Oxford Musculoskeletal Biobank, Nuffield Department of Orthopaedics Rheumatology and Musculoskeletal Sciences, University of Oxford, under approved research ethics committee and regulatory approvals (REC reference 09/H0606/11+5).

### Imaging and analysis

Light-sheet imaging was performed on an Ultra-Microscope 2 system (Miltenyi Biotech) using a 2X CDC objective. The imaging cuvette was filled with RI-matched microscopy oil (Sigma-Aldrich, RI 1.516) and acquisition was done using the Imspector Pro software.

Confocal imaging was performed on a Zeiss 880 upright confocal microscope using 5X, 10X and 20X objectives. Acquisition was done on the Zen Black software. For confocal imaging, samples were mounted on cuvettes made of vacuum grease on microscopy slides, filled with the appropriate RIM reagent and under a coverslip, or on a custom 3D-printed cuvette with coverslips. A custom 3D-printed imaging chamber was designed for imaging of cleared organoids while maintaining immersion in refractive index-matching solution. The chamber has the footprint of a standard microscope slide (76 × 26 mm) and holds samples immersed between two coverslips, creating a sealed imaging volume suitable for both upright and inverted microscopy. STL and editable STEP files are provided to allow reproduction and adaptation of the chamber for alternative sample sizes or imaging approaches (10.5281/zenodo.20827453).

HFF-1 organoid imaging was performed on an Evident FV4000 confocal laser scanning microscope at the Cellular Imaging Core Facility, Centre for Human Genetics, University of Oxford. Images were obtained on a 10x air objective, standard working distance. Organoids were processed using CUSSCO protocol, placed into a microscopy grade 96-well plate and wells topped up with 200ul OrganoRIM.

#### Sample transparency on grid and organoid size measurements

All samples were imaged pre- and post-clearing using a stereomicroscope over a grid with squares of 1.44 mm by 1.22mm. Organoids were imaged pre- and post-treatment, and their maximum diameter was measured using ImageJ on each image. Size change was quantified per organoid as the percentage difference between post- and pre-clearing diameter, where negative values indicate shrinkage and positive values indicate expansion.

#### Image analysis

3D visualisation of light-sheet microscopy images as performed using Imaris Viewer (Bitplane, version 10.2.0). Confocal images were visualised using FIJI (ImageJ, version 2.16.0/1.54p) [38]. Quantitative analysis of fluorescence signal preservation following the different clearing methods in HDF organoids and murine tissue slices was performed in FIJI. For DAPI, CD31 and PDGFRα labelling, fluorescence signal intensity was quantified along the z-axis at 10 µm intervals. To exclude background and empty regions within the field of view (FOV), only pixels with fluorescence intensities >5 arbitrary units (au) were included in the analysis. Signal-positive area was calculated as the proportion of the FOV containing fluorescence above the same threshold. To account for differences in sample size introduced by the clearing procedures, imaging depth was normalised to the total imaged depth of each organoid prior to analysis.

### Statistical testing

Statistical analysis was performed using GraphPad Prism version 10.6.0 for Mac, GraphPad Software, Boston, Massachusetts USA, www.graphpad.com.

## Results

### Development of OrganoRIM for organoid-compatible refractive index matching

To address the lack of clearing strategies for large organoids, we aimed to develop a protocol specifically optimised for samples in the ∼300 µm to 3 mm size range (Fig. 1A). This required a RIM reagent capable of rendering large organoids transparent while preserving their fragile structure, together with a fluorescence-preserving depigmentation and delipidation strategy and an adapted immunolabelling approach.

As an initial step, we explored whether an existing aqueous RIM reagent could be repurposed for large organoid imaging while preserving the fragile Matrigel-supported architecture of these cultures. We focused on urea-free formulations and selected CUBIC-R+ as a promising candidate. Although CUBIC-R+ provided effective refractive index matching, fragile organoid preparations occasionally showed partial structural disintegration following prolonged incubation or storage. In addition, CUBIC-R+ was prone to crystallisation under lower ambient temperatures commonly encountered in microscopy rooms and became costly when used at scale. Together, these considerations highlighted the need for a RIM specifically optimised for the structural and compositional properties of delicate organoid cultures.

To develop a new aqueous RIM overcoming these limitations: we aimed to achieve an RI exceeding 1.5 to suppress light scattering and therefore increase transparency [42], while approaching the RI of proteins (∼1.6) to minimise RI mismatches within the tissue [43]. In addition, matching the RI as closely to that of glass (RI =1.52) reduces optical mismatches between the sample, coverslip (if used) and objective lens [44]. We selected 2,2′-thiodiethanol (TDE), a compound previously used as a RIM, as a starting point [45, 46]. Although pure TDE can reach an RI of 1.52, high concentrations (>80%) results in substantial fluorescence quenching [46, 47]. Consequently, existing approaches have used TDE at 47% - 63% in PBS, achieving RI values of 1.42 - 1.45 [45]. To further increase the RI while maintaining a urea-free formulation, we incorporated iohexol (also known under the trademark names Histodenz or Nycodenz), a water-soluble, non-ionic density gradient medium used in several other RIMs, including EZ View [48]. Stepwise addition of TDE and iohexol to water resulted in a logarithmic increase in RI that fit a one-phase association model, with RI values consistently approaching ∼1.52 when combining 11 ml of TDE and 11 g of iohexol in 5 ml of water (Fig. 1B). We termed this new RIM solution OrganoRIM. Importantly, immersion of organoids in OrganoRIM did not compromise tissue morphology, consistently rendered organoids transparent (Fig. 1C). Further, the relative proportions of TDE and iohexol can be adjusted to attain a range of RI values, enabling adaptation of OrganoRIM to different clearing workflows and imaging modalities. Collectively, these properties establish OrganoRIM as a flexible, low-toxicicity, and reproducible RIM specifically suited to organoid clearing.

### CUSSCO enables rapid clearing and immunolabelling of large organoids and small murine organs

Next, we optimised depigmentation, delipidation, and immunolabelling conditions tailored to large organoids. To achieve this, we combined the aqueous, detergent-based delipidation reagent from the CUBIC method, CUBIC-L [16] with a modified version of the immunolabelling strategy described in iDISCO+ [11]. Solvent-free pre-treatment is particularly well suited to smaller and less pigmented samples such as organoids, offering the advantages of preserved endogenous fluorescence and low-toxicity. In addition, the immunostaining approach established in the iDISCO+ protocol remains a gold-standard in the field of whole-organ antibody labelling [11].

To account for the smaller size and softer mechanical properties of organoids compared with whole organs, and to minimise overall protocol duration, all incubation steps were substantially shortened. Antibody incubations were performed at room temperature, as we observed more homogenous labelling and reduced antibody accumulation at sample edges (Supplementary Fig.1A). From fixation to imaging, the complete protocol requires only four days. We termed this protocol CUSSCO (**C**ombined **U**ser-friendly **S**trategy for the **S**taining and **C**learing of large **O**rganoids, Fig. 1D). [12, 17, 46]

To facilitate imaging of large, cleared organoids, we developed custom mounting approaches compatible with both upright and inverted microscopy systems. Organoids were mounted in vacuum grease cuvettes on microscopy slides, allowing samples to remain immersed in their respective RIM solutions during imaging on upright confocal microscopes (Fig. 1D). In parallel, a 3D-printed sample holder was designed for imaging on inverted systems while maintaining organoids immersed in RIM solution (Fig. 1D). To further improve practicality for light-sheet imaging, we addressed limitations associated with filling large imaging chambers using aqueous refractive index matching solutions. Instead of conventional aqueous RIM reagent, we used a cost-effective RI-matched immersion oil (RI = 1.516) within the imaging chamber while maintaining samples immersed in OrganoRIM. In addition to reducing cost, the immersion oil was stable at lower temperatures and reduced sample drift owing to its high viscosity.

We next aimed to assess whether CUSSCO performs robustly across diverse organoid systems containing complex biological structures, such as vascular and neuro-glial networks that are difficult to fully appreciate using conventional two-dimensional sectioning approaches. We applied the workflow to a range of additional large organoids, including iPSC-derived hair-bearing skin organoids [35, 49] (Fig. 1E), which reached up to ∼3 mm in diameter, blood vessel organoids [36] (Fig. 1F), HFF-1 organoids (Fig. 1I) and synovial organoids generated from both rheumatoid arthritis (RA) and osteoarthritis (OA) tissue (Fig. 1G, H). To determine whether CUSSCO preserved endogenous fluorescence, we included an iPSC-derived hair-bearing skin organoid system expressing a GFP reporter [49] (Fig. 1E). Across all organoid models tested, CUSSCO enabled efficient clearing, robust preservation of endogenous fluorescence, consistent immunolabelling, and full-thickness 3D imaging.

To determine whether CUSSCO was similarly compatible with small murine organs, we next applied the workflow to murine skin (Fig. 1J) and whole aortas (Fig. 1K). Across both tissues, CUSSCO enabled rapid clearing within four days post-fixation while preserving endogenous EGFP reporter fluorescence and supporting consistent CD31 antibody penetration throughout vascular structures (Fig. 1J). In addition, the workflow enabled visualisation of both large-scale tissue architecture and individual cellular populations, including macrophages (Fig. 1K).

Together, these findings establish CUSSCO as a rapid, scalable and broadly applicable workflow for clearing, immunolabelling and imaging large complex organoids across diverse biological systems.

### Benchmarking CUSSCO for deep imaging of large organoids

To assess the performance of CUSSCO, including the use of OrganoRIM as a RIM reagent, we benchmarked it against commonly used organoid clearing approaches: a fructose-glycerol-based method [26] and an adapted Sca*l*eS protocol [27], previously identified as a highly effective alternative [28]. Both approaches rely on glycerol- and sugar-based RIM solutions. Performance was assessed in terms of imaging depth, antibody penetration and signal intensity. In parallel, we tested whether immersion in OrganoRIM alone could improve organoid transparency while substantially reducing overall processing time.

For benchmarking, we used human dermal fibroblast (HDF) organoids co-cultured with human umbilical vein endothelial cells adapted from [34] by replacing synovial fibroblasts with human dermal fibroblasts (HDFs), as these multicellular organoids reproducibly reached ∼1–1.5 mm in diameter within one week (Fig. 2B). Samples were stained for the fibroblast marker PDGFRα, the endothelial marker CD31 and DAPI. OrganoRIM immersion alone was combined with a generic immunolabelling workflow routinely used in the laboratory (see Methods Immuno-labelling section) without prior delipidation or depigmentation, to assess whether simple immersion-based clearing was sufficient for imaging large organoids.

**Figure 2.**
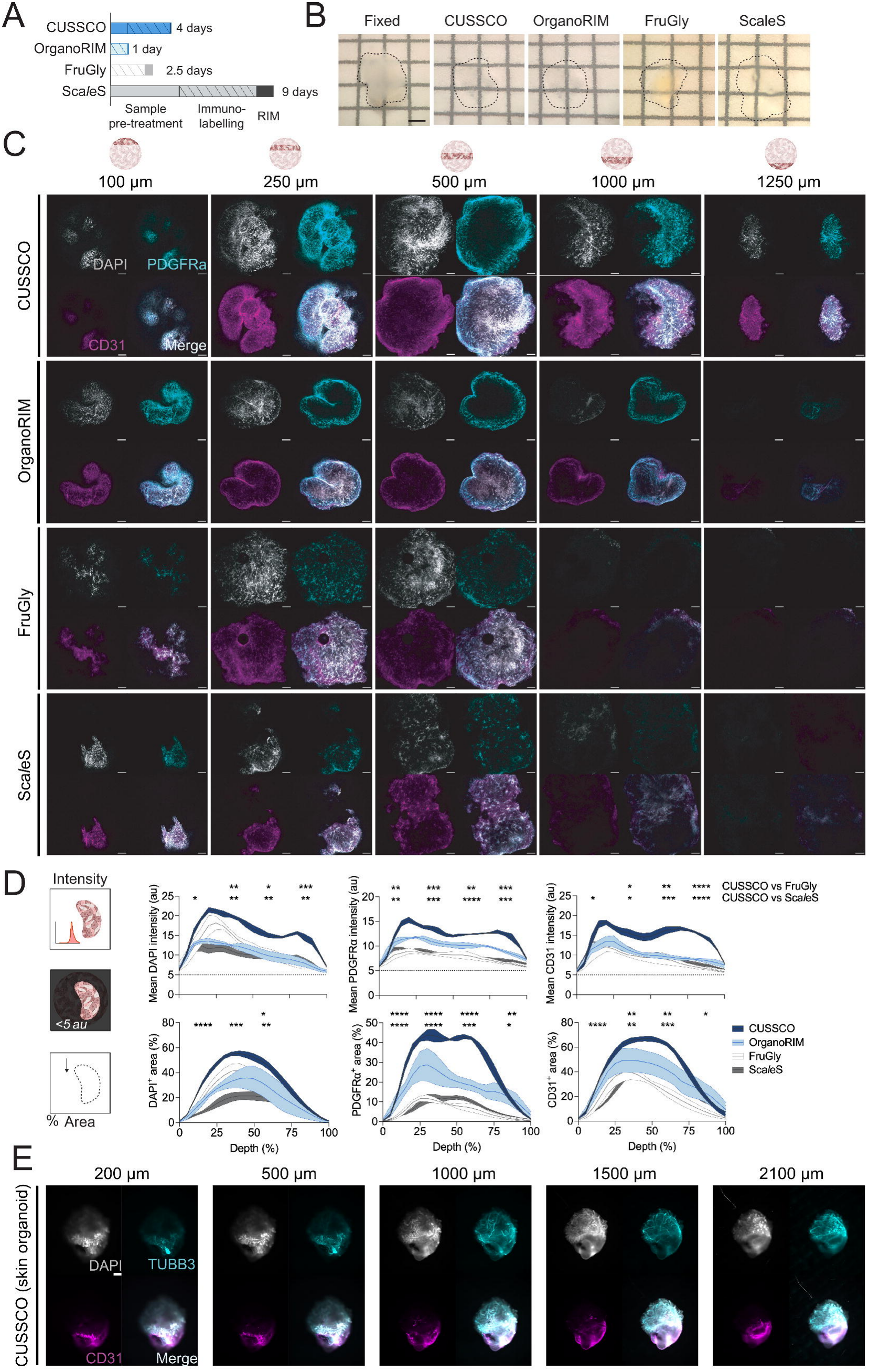
CUSSCO enables deep imaging of large organoids while preserving fluorescence throughout their full volume. **(A)** Schematic comparison of the time required to complete the major workflow steps from fixation to imaging for different organoid-clearing approaches. FruGly=Fructose-Glycerol. **(B)** Representative stereo microscopy images of HDF organoids before treatment and following clearing with the indicated approaches. Scale bar = 1 mm. **(C)** Confocal images of HDF organoids cleared using the indicated methods and immunolabelled for nuclei (DAPI), endothelial cells (CD31, R&D Systems), and stromal cells (PDGFRα). Representative single optical sections are shown at increasing imaging depths (100-1250 µm) using identical brightness and contrast settings across conditions. Scale bars = 200 µm. Representative of n=10 HDF organoids for CUSSCO. **(D)** Quantitative analysis of fluorescence signal intensity (top row) and fraction of tissue area containing detectable fluorescence signal (>5 arbitrary units) (bottom row) across imaging depth for DAPI, CD31, and PDGFRα. Area-under-the-curve (AUC) quantifications per quartile were compared using two-way ANOVA. *P < 0.05, **P < 0.01, ***P < 0.001, ****P < 0.0001. Data are mean ± s.e.m. n = 3 organoids for OrganoRIM; n = 4 organoids for all other conditions. **(E)** Light-sheet images of iPSC-derived skin organoids cleared using CUSSCO and immunolabelled for nuclei (DAPI), neurons (TUBB3), and endothelial cells (CD31, DAKO). Representative single optical sections are shown at increasing imaging depths (200-2100 µm) using identical brightness and contrast settings across conditions. Scale bars = 1 mm. Representative of n=20 organoids.

The different approaches varied significantly in processing time (Fig. 2A). All approaches rendered organoids visibly transparent when assessed by brightfield stereomicroscopy on background grid (Fig. 2B). We next quantified changes in sample diameter following clearing, based on brightfield stereo microscopy before and after treatment. Fructose–glycerol clearing, OrganoRIM immersion, and CUSSCO all resulted in mild and comparable tissue shrinkage, while ScaleS-cleared samples exhibited swelling (Supplementary Fig. 1A). In addition, Sca*l*eS-treated samples appeared flattened and structurally distorted relative to other conditions, potentially caused by the high urea content of this method’s buffers. This in contrast to a previous study, in which this method was shown to cause mild shrinking of smaller organoids [28].

To evaluate achievable imaging depth and assess signal uniformity and preservation across depth (i.e. along the z-axis), cleared organoids were imaged throughout their full thickness (∼1250 µm), with representative optical sections shown at selected depths (Fig. 2C). In fructose–glycerol– and Sca*l*eS-cleared samples, fluorescent signal intensity sharply declined between 500 µm and 1000 µm of depth, whereas signal penetration increased to 1250 µm following OrganoRIM immersion and CUSSCO clearing (Fig. 2C). These trends were consistent across both nuclear (DAPI) staining and CD31 and PDGFRα antibody labelling (Fig. 2C).

To quantitatively compare antibody and light penetration across clearing methods, fluorescence signal intensity and the fraction of tissue area exhibiting detectable signal were quantified as functions of normalised imaging depth (see Materials and Methods), thereby accounting for differences in organoid size induced by the different clearing procedures. CUSSCO-cleared organoids exhibited minimal loss of fluorescence intensity and signal-positive area across the entire imaged depth (>1250 µm), whereas fructose–glycerol- and Sca*l*eS-cleared samples showed a marked decline in both metrics beyond ∼500 µm (Fig. 2D). OrganoRIM immersion alone yielded performance comparable to these existing approaches while requiring only one hour of clearing after standard immunolabelling (see Material and Methods).

To validate that this approach was compatible with larger (>2 mm in diameter) organoids, we also imaged iPSC-derived human skin organoid after CUSSCO clearing and immunolabelling, for nuclei (DAPI), neurons (TUBB3), and endothelial cells (CD31, DAKO) throughout their full thickness (∼1250 µm) by light-sheet microscopy, with representative optical sections shown at selected depths (Fig. 2E). The preservation of signal intensity over the entire sample thickness was also evaluated (Supplementary Fig. 1B).

Combined with its broad applicability across diverse organoid and murine systems (Fig. 1E-K), these findings establish that CUSSCO enables uniform clearing and immunolabelling of large (>300 µm) organoids, supporting imaging throughout their full 3D volume. In addition, simple OrganoRIM immersion rapidly improves organoid transparency and imaging depth while requiring only minimal additional processing following immunostaining.

### E-CUSSCO enables whole-organ clearing, immunolabelling and downstream multimodal imaging

Having established that CUSSCO enabled robust clearing and immunolabelling of large organoids and tissue slices, we next investigated whether the workflow could be extended to whole murine organs as an alternative to existing whole-organ clearing approaches such as iDISCO+, CUBIC and EZ Clear (Fig. 3A) [11, 16, 48]. While solvent-based methods including iDISCO+ achieve high tissue transparency, they rely on toxic organic solvents and frequently compromise endogenous fluorescent reporters. Similarly, EZ Clear relies on organic solvent-based delipidation steps and therefore shares some of the same toxicity-associated limitations. In contrast, aqueous-based approaches such as CUBIC preserve endogenous fluorescence. Although commercial CUBIC-based immunolabelling kits are available, these remain relatively costly, are primarily optimised for brain tissue, and offer limited flexibility for protocol adaptation. In addition, several whole-organ clearing workflows require prolonged processing times, with iDISCO+ taking ∼18.5 days from fixation to imaging [11] and commercial CUBIC-based workflows requiring approximately two weeks [50] (Fig. 3A).

**Figure 3.**
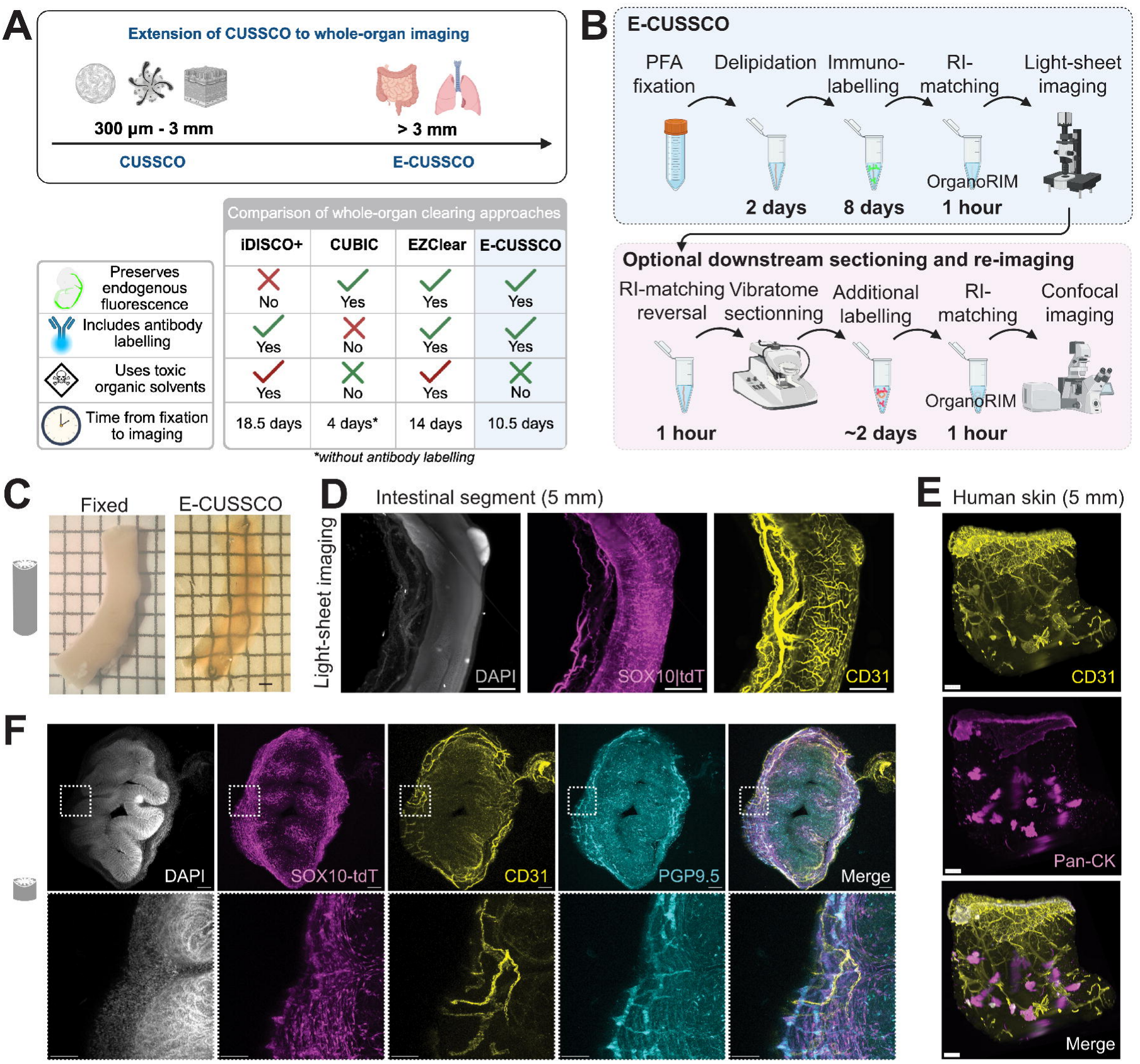
E-CUSSCO enables low-toxicity whole-organ clearing, immunolabelling and downstream multimodal imaging while preserving endogenous fluorescence. **(A)** Overview of existing whole-organ clearing approaches, including workflow duration, use of toxic reagents, preservation of endogenous fluorescence, and compatibility with antibody-based immunolabelling. **(B)** Schematic overview of the E-CUSSCO workflow for processing murine mucosal tissues, including fixation, clearing, immunolabelling, full-thickness 3D imaging, downstream image analysis, and optional sectioning and re-imaging steps, with approximate durations indicated for each stage. **(C)** Representative stereo microscopy images of murine intestinal segments before treatment and following E-CUSSCO clearing. **(D)** Light-sheet images of murine intestinal segments following E-CUSSCO clearing and immunolabelling, showing preservation of the endogenous Sox10-tdTomato glial reporter signal together with DAPI nuclear staining and CD31 (R&D Systems) immunolabelling of endothelial cells. Scale bar = 1 mm. Representative of n=20 intestinal segments. Approximate Z-axis sample thickness in parenthesis **(E)** Light-sheet images of a human resection skin sample cleared and immuno-labelled with Pan-CK and CD31 (R&D Systems) by E-CUSSCO. Scale bar = 500 µm. Representative of n=4 skin samples. Approximate Z-axis sample thickness in parenthesis. **(F)** Confocal images of ∼500-µm-thick murine intestinal tissue sections generated from the samples shown in (C–D) following light-sheet imaging and reversal of refractive index matching by PBS washing. Tissue sections were re-immunolabelled for PGP9.5 while pre-existing DAPI, CD31 and endogenous Sox10-tdTomato signals from the original E-CUSSCO workflow remained preserved without additional re-staining. Scale bar = 200 µm (top), 100 µm (bottom). Representative of n=20 gut sections.

We therefore adapted CUSSCO for whole-organ processing by extending incubation times to account for increased tissue size and density, generating an extended workflow termed E-CUSSCO (Fig. 3B). Following clearing and immersion in OrganoRIM, colonic segments became visibly transparent (Fig. 3C). This protocol preserved endogenous fluorescent reporter signals and supported efficient antibody penetration, as observed by light-sheet imaging (Fig. 3D). E-CUSSCO was also successfully applied to intestinal murine tissues as well as whole human skin biopsy samples (Fig. 3E).

Samples shown after light-sheet imaging in Fig. 3D were also opened longitudinally and laid as flat whole mounts on microscopy slides. This allowed for the imaging of all the main gut layers from the tunica musclaris to the lumen (Supplementary Fig. 1C). Additionally, we were then able to segment both the vascular and glial networks throughout the entire gut wall (Supplementary Fig. 1D).

Finally, we investigated whether E-CUSSCO-processed samples remained compatible with downstream sectioning, additional rounds of immunolabelling and higher-resolution imaging. Following light-sheet imaging, samples were removed from OrganoRIM and washed in PBS to reverse refractive index matching. Thick vibratome sections (∼500 µm) were subsequently prepared, before being re-immunolabelled and cleared using the CUSSCO protocol. In addition to preserving endogenous fluorescent reporter signals acquired during whole-organ imaging, E-CUSSCO-treated tissues remained compatible with subsequent immunolabelling following sectioning, enabling detection of additional cellular and structural markers using alternative imaging methods, such as confocal microscopy (Fig. 3F). Using this method, we were able to re-stain and image mouse colonic segments by confocal microscopy.

Together, these findings establish E-CUSSCO as a flexible and accessible workflow for whole-organ clearing and immunolabelling that preserves endogenous fluorescence, supports deep 3D imaging, and remains compatible with downstream sectioning, further immunolabelling and multimodal imaging approaches. E-CUSSCO-processed tissues can therefore be interrogated both at the whole-organ level by light-sheet microscopy and subsequently at higher cellular resolution following re-sectioning and confocal imaging.

## Discussion

In this study, we address a methodological gap created by the growing need to image biological samples in the ∼300 µm to 3 mm size range. This intermediate class of samples, which includes many contemporary organoid and tissue-slice models, falls between thin sections and whole organs and is poorly served by existing clearing workflows, despite major advances in 3D imaging enabled by tissue-clearing technologies [11, 16, 48]. By developing CUSSCO together with the organoid-optimised refractive index matching reagent OrganoRIM, we provide a modular workflow tailored to this increasingly important class of samples. A key feature of CUSSCO is that it combines aqueous-based clearing with optimised immunolabelling in a workflow that is gentle enough for fragile samples, addressing the commonly reported trade-off between efficient tissue clearing and preservation of tissue integrity [8].

Additionally, CUSSCO’s shorter incubation times make this method considerably faster than whole-organ clearing approaches such as EZ Clear, CUBIC, and iDISCO+, which were originally developed for larger and denser rodent brain clearing and therefore require prolonged incubations [11, 16, 48]. This is particularly important for large organoids, where protocols designed for smaller samples often become impractical, while whole-organ methods can be unnecessarily aggressive or time-consuming. Existing organoid clearing approaches involve trade-offs between clearing efficiency, fluorescence preservation, tissue morphology, processing time and compatibility with downstream imaging, resulting in compromises that are often suboptimal for fragile and relatively large organoid models. For example, in our hands, Sca*l*eS caused sample deformation in our hands, likely due to the very high urea concentrations used throughout the protocol (7–8 M, compared with physiological concentrations in the 2.5–7.8 mmol range), while glycerol-based refractive index matching solutions are highly viscous and difficult to use with immersion imaging workflows [26-28]. Another limitation of urea- and sugar-rich RIM solutions is their propensity to crystallise, particularly under the lower ambient temperatures commonly encountered in microscopy facilities.

Beyond these chemical and practical limitations, relying on commercial clearing reagents can introduce additional constraints including cost, formulation transparency and experimental flexibility. In contrast, the defined composition of OrganoRIM enables direct control over reagent properties, such as its RI, facilitating adaptation to different sample types and imaging requirements.

The performance of OrganoRIM further highlights the importance of tailoring refractive-index matching reagent composition to the optical and mechanical properties of the sample, rather than relying on a single formulation: by avoiding urea, glycerol and highly concentrated sugars, it supports optical clearing of large organoids while remaining compatible with delicate samples and immersion imaging. Its simple aqueous composition further enables adaptation across a range of imaging modalities and clearing workflows. CUSSCO also extends naturally to thicker tissue slices and to soft whole organs, where deep imaging remains challenging but the same design principles still apply. In these contexts, the combination of gentle delipidation, fluorescence-preserving immunolabelling and flexible mounting allows efficient imaging without the need for more destructive workflows. The ability to adapt the same chemistry across organoids, tissue slices, biopsies and whole organs underscores the practical value of a modular approach. In addition, our workflow enabled sequential imaging of the same sample at multiple scales, combining whole-organ 3D imaging by light-sheet microscopy with higher-resolution confocal imaging following re-sectioning and subsequent immunostaining. These downstream applications were facilitated by the hydrophilic and non-destructive nature of the E-CUSSCO workflow together with the low phototoxicity of light-sheet imaging.

More broadly, these results suggest that future clearing strategies should be designed around sample size, tissue fragility and downstream imaging requirements rather than one-size-fits-all protocols [8]. As organoid systems and *ex vivo* tissues continue to increase in complexity, workflows such as CUSSCO and E-CUSSCO may help make high-resolution three-dimensional imaging more accessible across a wider range of biological applications.

## Acknowledgements

We thank Jean-Baptiste Richard for his help in naming the CUSSCO protocol; Zofia Varyova and Kim Midwood for leading a collaborative project that resulted in a Cancer Research UK grant, which was used in part to support this work; Erik Mosley for his assistance with gut section imaging; Helena Coker and Kseniya Korobchevskaya for their imaging support as managers of the Kennedy Institute Microscopy Facility; ; as well as Katie Holden at the Cellular Imaging Core Facility, Centre for Human Genetics and Nora Nej at the Botnar Research Centre for their support during HFF-1 organoid imaging. Matthias Friedrich and Calliope Dendrou for their feedback on the manuscript’s draft; and Peter Gordon and Alessandro Ciccarelli for sharing their expertise and providing valuable input on tissue clearing and light-sheet microscopy throughout the development of the CUSSCO protocol.

Some figures were created with BioRender (biorender.com).

---

**Supplementary Figure 1** | **Supporting data for application of CUSSCO and OrganoRIM. (A)** Quantification of organoid diameter changes following clearing, measured by stereo microscopy before and after treatment. Each dot represents one individual organoid. **(B)** Quantitative analysis of fluorescence signal intensity across imaging depth for DAPI, TUBB3, and CD31 of iPSC-derived skin organoids (n = 3). **(C)** Confocal imaging of whole-mount mouse colons. The tissue was cut open and laid flat after light-sheet imaging without further immuno-labelling. The imaging is shown going from the muscularis (left) to the luminal side (right). Scale bar = 100 µm. **(D)** Binary segmentation mask of the vascular and glial networks along the depth of the gut wall.

