## Supplementary figures and images for "CUSSCO: A clearing method optimised for large and complex organoids"

### Supplementary fig. 1

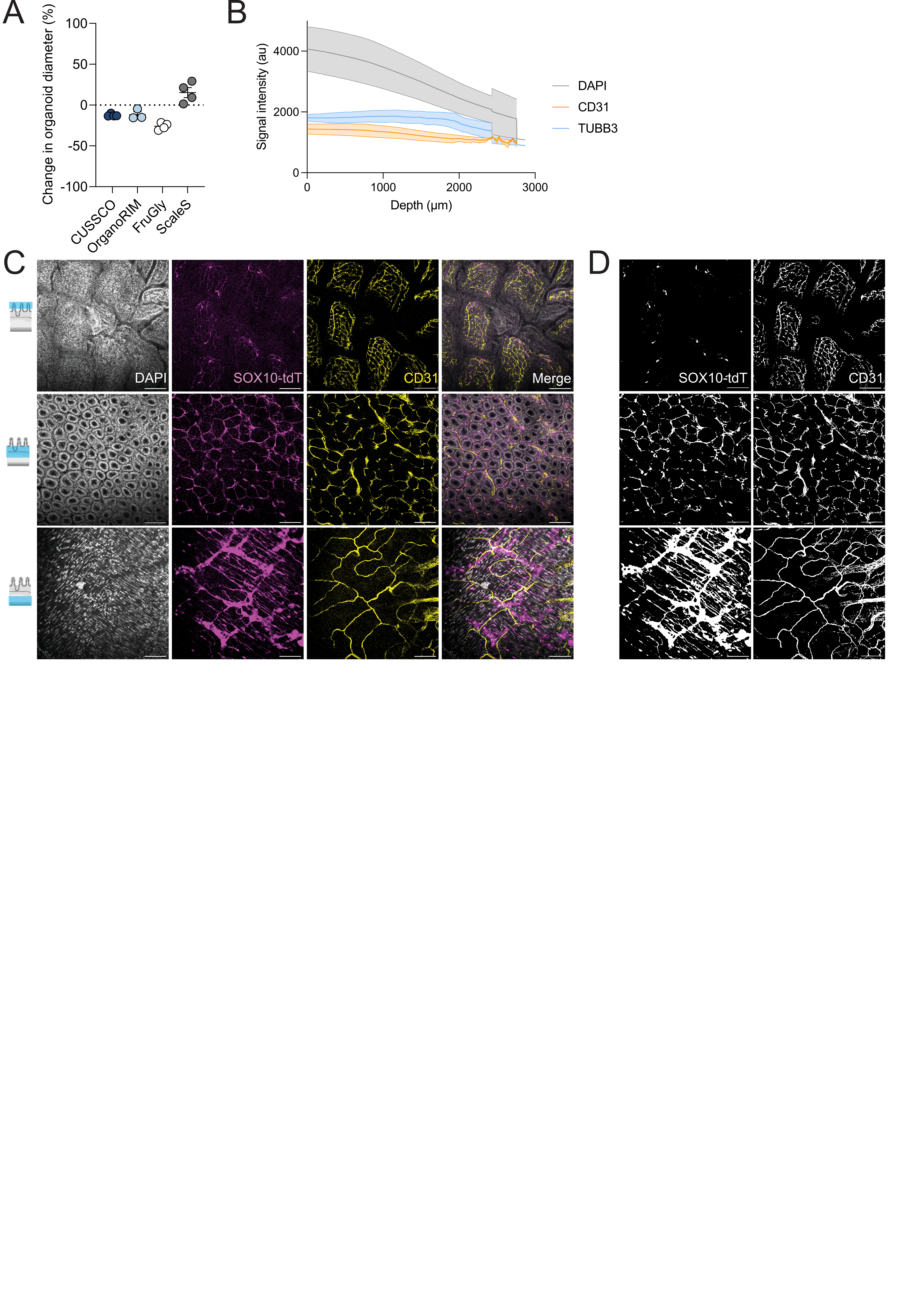
